# Synonymous recoding enables single-transformation assembly and subsequent testing of yeast chromosomes with over 13,000 substitutions

**DOI:** 10.64898/2026.12.14.773977

**Authors:** Cara B. Hull, Daniel T. Lusk, Elizabeth A. Moore, Ian M. Ehrenreich

## Abstract

Synthetic genomics enables direct tests of how chromosome-scale changes affect cellular function and fitness, but de novo assembly of whole chromosomes remains a major bottleneck. The budding yeast *Saccharomyces cerevisiae* efficiently assembles complete bacterial genomes and large segments of mammalian genomes from overlapping fragments. However, de novo assembly of synthetic versions of its own chromosomes is hindered by the ability of incoming fragments to recombine with homologous sequences in the corresponding native chromosome rather than with one another. Here, we overcome this limitation using chromosome-scale synonymous recoding to introduce substantial nucleotide divergence between the synthetic DNA fragments being assembled and the native chromosome while preserving protein sequences and most intergenic DNA. Across a 30-kb interval spanning approximately one-sixth of Chromosome I, we compared four recoding designs–two based on naturally occurring synonymous variants from related species and two using distinct synthetic schemes–and found that junctions with greater divergence from the native sequence were assembled correctly more often. We then assembled two whole-chromosome designs containing 13,502 and 25,134 substitutions, each from 55 synthetic DNA fragments in single transformations. We recovered multiple complete chromosome assemblies for both designs, but only the less extensively recoded design could replace native Chromosome I. This design used synonymous codons from the distantly related congener *S. eubayanus* and yielded a euploid strain with no detectable growth impairment under standard laboratory conditions. These results establish a platform for assembling synthetic yeast chromosomes in vivo in the presence of their native counterparts and testing how defined chromosome-scale changes affect cellular function and fitness.

## Introduction

Compared with most existing genetic and genomic approaches, synthetic genomics provides a distinct experimental capability: complete chromosomes can be designed in silico, assembled from synthetic DNA fragments, and evaluated in living cells ^1–4^. This enables controlled tests of how defined chromosome-scale changes affect cellular function and fitness ^5–9^.

The budding yeast *Saccharomyces cerevisiae* has played a central role in synthetic genomics because its homologous-recombination machinery can assemble large DNA molecules from multiple overlapping fragments ^10–12^. This capability has enabled complete bacterial genomes and large segments of mammalian genomes to be assembled and maintained in yeast ^10,13,6,14–17^. However, extending this capability to synthetic versions of yeast’s own chromosomes poses a challenge: incoming fragments can recombine with homologous sequences in the corresponding native chromosome rather than with one another ^8^. This competition can prevent recovery of a complete synthetic yeast chromosome.

Synthetic yeast chromosomes have generally been constructed through stepwise replacement rather than assembled as separate molecules alongside their native counterparts. In the Synthetic Yeast Genome Project (Sc2.0), individual chromosomes were built by serially replacing native regions with synthetic DNA, using homologous recombination with the native chromosome to integrate successive segments ^5,18,19^. This strategy also allowed design defects to be identified and corrected as construction progressed ^19–21^. However, repeated rounds of assembly, integration, screening, and debugging make the process time-consuming. Building chromosomes in separate strains also typically requires genetic crosses to bring them together in a single strain ^19,20^.

CReATiNG has shown that complete yeast chromosomes can instead be assembled in a single transformation from cloned natural DNA segments joined using synthetic adapters—short, non-native sequences appended to segment ends that provide unique homology between adjacent segments in an assembly ^8^. Although this approach can rearrange or reduce existing DNA, it leaves the nucleotide sequence within each segment unchanged. By instead designing complete chromosome sequences in silico and synthesizing the corresponding DNA fragments, researchers can incorporate many specified nucleotide changes across a chromosome. Assembling these chromosomes de novo in a single transformation could accelerate the construction and analysis of a broader range of designs not found in nature, expanding the scope of synthetic genomics research in yeast. It could also allow new synthetic chromosomes to be built directly in strains that already carry others.

Using synthetic adapters to assemble such designs, however, restricts where fragments can be joined without compromising chromosome function: insertion within coding regions would disrupt coding sequences, whereas insertion into promoters could alter gene regulation. The challenge is therefore to provide overlaps that favor recombination between synthetic fragments rather than with native DNA, without inserting additional DNA into coding or regulatory regions. Synonymous recoding, in which nucleotide substitutions change codons without changing the amino acids they specify, offers a potential solution by creating divergence from native sequence without altering the encoded proteins or requiring changes to intergenic DNA. We reasoned that overlaps within recoded coding regions could remain identical between adjacent synthetic fragments but diverge from the corresponding native sequence, thereby favoring recombination between the fragments rather than with the native chromosome ^22^ (Figure 1A).

**Figure 1.**
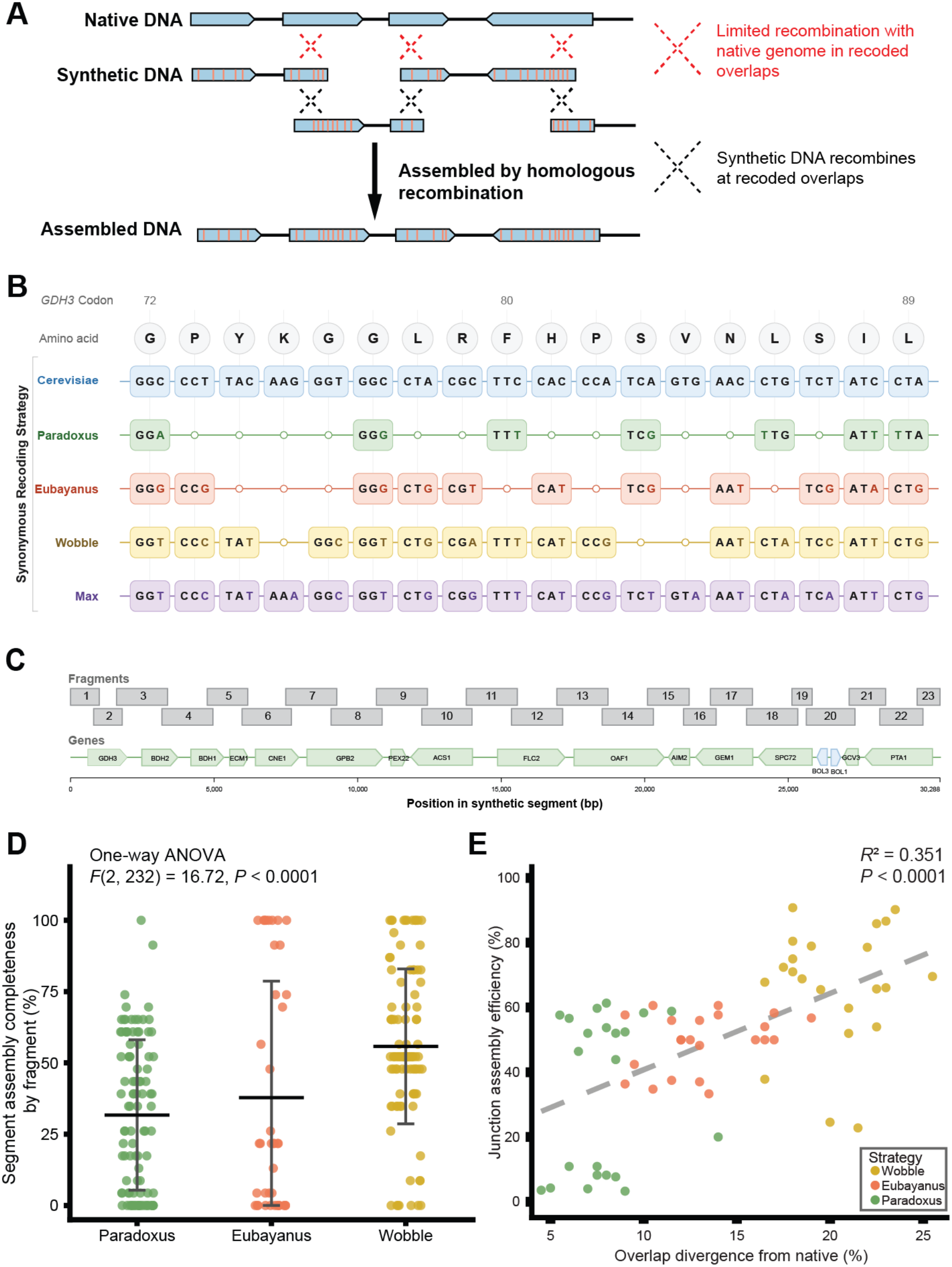
Synonymous recoding promotes multi-fragment assembly of synthetic yeast DNA alongside native chromosomes. **A.** Synonymous recoding preserves identical overlaps between adjacent synthetic fragments while reducing similarity to native DNA, favoring recombination between fragments rather than with the native chromosome. **B.** Native and synonymously recoded codons across an 18-amino-acid segment of GDH3, with the four schemes ordered by increasing nucleotide divergence from the native sequence. In the recoded rows, circles represent unchanged codons, while boxes show replacement codons. Black letters indicate unchanged nucleotides, whereas colored letters indicate nucleotide substitutions. **C.** Design of the chromosome segment used for testing, with Paradoxus as an example. Synthetic DNA fragments are colored. In this design, *BOL1* and *BOL3* were not recoded. **D.** Assembly completeness for the 30-kb Chromosome I segment, measured as the percentage of 23 fragments present and recoded. Each point represents one sequenced candidate (Paradoxus, *n* = 98; Eubayanus, *n* = 40; Wobble, *n* = 97). Central and outer lines indicate the mean and ±1 SD, respectively. **E.** Junction assembly efficiency relative to overlap divergence from native sequence. Efficiency is the percentage of candidates within a design with both flanking fragments present and recoded. Each point represents one design–junction combination (22 per design; 66 total). The dashed line shows the linear regression fit (*R*² = 0.351; nominal *P* = 1.6 × 10⁻⁷).

Although synonymous substitutions are often considered neutral or nearly neutral, some can alter molecular processes in ways that affect growth and fitness ^23–26^. The proportion of synonymous substitutions that affect fitness, and the magnitude of those effects, remain debated ^26–28^. We reasoned that synonymous variants observed in related species might be more likely to be tolerated than synthetic alternatives selected without regard to whether they occur naturally ^28^, but the effects of either recoding strategy in the recipient genome remain uncertain. The consequences of introducing many substitutions of either type across a chromosome must therefore be evaluated experimentally to identify designs that balance the divergence needed for assembly against preservation of chromosome function ^29,30^.

Here, we test whether synonymous recoding can overcome native-homology interference and enable computationally designed versions of Chromosome I to be assembled de novo from synthetic DNA fragments in a single transformation. Across segment- and chromosome-scale designs, we determine how divergence from native sequence affects assembly, whether the recoded DNA can replace its native counterpart, and how strains carrying recoded chromosomes differ in growth, gene expression, and protein abundance.

## Results

### A maximally recoded segment assembles in vivo but does not replace its native counterpart

Synonymous recoding alters protein-coding DNA without changing the encoded amino acids, but substitutions can be chosen according to different design principles. We first tested whether maximizing synonymous divergence from native DNA could enable de novo assembly of a synthetic yeast chromosome segment. We reasoned that if native-homology interference prevented assembly even at maximal synonymous divergence, less divergent designs would also be unlikely to assemble (Figure 1A). We named this design Max because, for each native codon, we selected a codon that encoded the same amino acid but differed at as many nucleotide positions as possible (Figure 1B).

We applied the Max recoding strategy to a 30-kb segment of *Saccharomyces cerevisiae* Chromosome I that we use to prototype chromosome-engineering approaches in our laboratory ^31^. This segment contains (in order along Chromosome I): *GDH3*, *BDH2*, *BDH1*, *ECM1*, *CNE1*, *GPB2*, *PEX22*, *ACS1*, *FLC2*, *OAF1*, *AIM2*, *GEM1*, *SPC72*, *BOL3*, *BOL1*, *GCV3*, and *PTA1* (Supplementary figure S1). Importantly, *PTA1* is an essential gene, allowing us to test whether a recoded segment can support viability after deletion of the native segment ^32^. Max introduced 9,672 substitutions across 17 protein-coding genes, corresponding to 39% divergence within coding regions. This design and all subsequent designs were intended to preserve gene order and amino acid sequences within retained regions. We preserved nearly all intergenic DNA but introduced a limited number of deletions within repetitive sequences to meet DNA-synthesis requirements.

The segment was divided into 21 synthetic DNA fragments ranging from 1,069 to 1,800 bp (mean: 1,662 bp; median: 1,797 bp), with approximately 200-bp overlaps within recoded coding regions (Supplementary tables S1, S2). The overlaps were identical between adjacent synthetic fragments but divergent from the corresponding native sequence to discourage recombination with the native chromosome. All fragments and the linearized pASC1 bacterial artificial chromosome (BAC)/yeast artificial chromosome (YAC) assembly vector carrying *URA3* were introduced into BY4742 in a single transformation. Transformants were selected on agar lacking uracil.

We screened 12 transformants by colony PCR at one assembly junction. Five yielded clear PCR products of the expected size, whereas the remaining seven may have carried recircularized pASC1 (Supplementary figure S2). Plasmid DNA was extracted from these five PCR-positive transformants and introduced into *Escherichia coli* for propagation, but only four samples yielded bacterial colonies. Pooled Oxford Nanopore sequencing confirmed recovery of the complete recoded segment, and diagnostic restriction digestion supported the expected insert size in all four recovered plasmids (Supplementary figure S3). These results demonstrated that a maximally recoded segment could be assembled in vivo in the presence of its native counterpart (Supplementary figure S4).

We next tested whether the assembled segment could replace its native counterpart in yeast. In one of the four strains carrying a verified complete Max assembly, we targeted the native segment for deletion using CRISPR–Cas9 and a marker cassette flanked by sequences homologous to the segment boundaries. All eight transformants examined were aneuploid and retained an intact native segment on an additional copy of Chromosome I (Supplementary figure S5). Thus, no strains carrying the Max segment without an intact native copy were recovered under the conditions tested. We therefore tested less divergent recoding schemes that might support both assembly and native-segment replacement.

### Less divergent recoding schemes enable assembly and native-segment replacement

We next tested three less divergent recoding schemes across the same Chromosome I segment to identify designs that could both assemble and support viability after deletion of the native sequence. The evolutionarily informed Paradoxus and Eubayanus designs used synonymous codons from *S. paradoxus* and *S. eubayanus*, respectively, at conserved amino acid positions in corresponding genes. These source species differ in their evolutionary distance from *S. cerevisiae*: *S. paradoxus* is its closest relative, whereas *S. eubayanus* belongs to a more distantly related lineage within the same genus. Across orthologous nuclear genes, nucleotide divergence from *S. cerevisiae* is approximately 11% for *S. paradoxus* and 24% for *S. eubayanus* ^33^. Both species can hybridize with *S. cerevisiae* ^34,35^. We reasoned that their naturally occurring synonymous variants might be better tolerated than those selected by Max, although this approach limits divergence to the variation available in the source species. The third design, Wobble, was synthetic, like Max, but restricted synonymous substitutions to third codon positions only when the original and replacement codons were decoded by the same tRNA ^36^ (Supplementary figure S6).

The Paradoxus, Eubayanus, and Wobble schemes introduced 1,770, 3,133, and 4,871 substitutions, corresponding to 7%, 13%, and 20% divergence within coding regions, respectively (Figure 1B). Each design contained 15 recoded protein-coding genes (Supplementary figures S7-S9). Unlike in Max, the nonessential genes *BOL1* and *BOL3* were retained without recoding because their promoter and coding sequences overlap. These overlapping features had been overlooked when designing Max. Simple loss of their function is unlikely to explain Max’s replacement failure, as viable strains lacking both genes have been reported ^37^. The designs preserved native gene order and amino acid sequences and retained the synthesis-related intergenic modifications introduced in Max. Each design was divided into 23 overlapping fragments to accommodate barcoding and synthesis requirements. Fragments ranged from 719 to 1,800 bp (mean: 1,539 bp; median: 1,742 bp), with 200-bp overlaps positioned within recoded coding regions (Supplementary table S1). These overlaps were identical between adjacent synthetic fragments but divergent from the corresponding native sequence(Figure 1C).

For each of the three alternative designs, the 23 synthetic fragments were combined with three vector pieces—one carrying the CEN/ARS elements required for maintenance as a YAC, the second carrying BAC copy-control elements, and the third carrying the yeast selectable marker *NatMX*. This split-vector design was used to reduce the background associated with the single linearized pASC1 vector used for Max. The CEN/ARS piece also contained random molecular barcodes to facilitate high-throughput sequence verification of pooled assemblies. Each design was tested independently by co-transforming all components into BY4742 in a single lithium acetate transformation.

After selection on agar medium, candidate assemblies were recovered from yeast and propagated in *Escherichia coli*. Pooled plasmid DNA was sequenced using Oxford Nanopore technology. Complete assemblies, defined as molecules containing all fragments in recoded form, accounted for 1 of 98 Paradoxus candidates (1%), 8 of 40 Eubayanus candidates (20%), and 11 of 97 Wobble candidates (11%). Mean completeness—the proportion of fragments that were present and recoded—differed significantly among designs: 31.7% for Paradoxus, 37.8% for Eubayanus, and 55.8% for Wobble (ANOVA, *P* = 1.6 × 10⁻⁷; Figure 1D). The entire native segment was instead recovered in 22 Paradoxus (22.4%), 12 Eubayanus (22.5%), and 7 Wobble (7.2%) candidates, suggesting capture of native DNA rather than assembly of synthetic fragments (Supplementary table S2). These results are qualitatively consistent with greater sequence divergence reducing competition from native DNA and favoring assembly of synthetic fragments.

We then examined assembly success at individual assembly junctions, where divergence from native sequence varied both within and among recoding schemes. For each junction, we defined assembly efficiency as the percentage of assemblies for a given design in which both flanking fragments were present and recoded. Assembly efficiency was positively associated with divergence from the native sequence (linear regression, *R*² = 0.351, *P* = 1.6 × 10⁻⁷; Figure 1E). This association further supports the hypothesis that synonymous recoding reduces competition from native DNA at recoded overlaps, which remain identical between adjacent synthetic fragments in a design but diverge from the corresponding native sequence.

We then tested whether complete Eubayanus and Wobble segment assemblies could support viability after deletion of the native segment. Although Paradoxus yielded one complete assembly among 98 candidates, its low recovery frequency made it less promising for whole-chromosome assembly, so we did not pursue it further. We replaced the native segment with a marker cassette using CRISPR–Cas9 targeting the native *GDH3* and *PTA1* genes at the segment boundaries, as in the Max deletion experiments. In contrast to Max, the selection marker successfully replaced the native segment in strains carrying Eubayanus or Wobble assemblies, yielding viable euploid strains in which the recoded segment was the sole copy of the targeted region (Supplementary figure S10). These results identify two recoding schemes that support both de novo assembly at frequencies sufficient for practical use and functional replacement of the native segment.

### Computational design of two recoded versions of Chromosome I

We next extended the Eubayanus and Wobble schemes to whole-chromosome designs because both supported segment assembly and native-segment replacement. We designed two 149,711-bp circular versions of Chromosome I containing 13,502 (Eubayanus) and 25,134 (Wobble) nucleotide substitutions. Both designs were intended to preserve native gene order and amino acid sequences within retained regions. Intergenic DNA in these regions was preserved, apart from small deletions in repetitive sequences required for DNA synthesis. We removed nonessential genetic elements to reduce repetitive DNA, limit potential off-target recombination, and allow assembly junctions to be positioned within recoded genes or selectable markers. These included native telomeric and subtelomeric sequences, retrotransposon-associated elements, *PAU7*, and the *DFP1–MST28* interval containing DUP240-family genes. *PAU7* was removed to limit potential off-target recombination with other members of its 24-gene family ^38^. The DUP240-family genes on Chromosome I occur in a tandem array that was too large for a single synthetic fragment. Two nonessential tRNA genes, *SUP56* (tRNA-Leu) and *YNCA0006C* (tRNA-Ser), were omitted to enable fragment synthesis. These deletions also removed five autonomously replicating sequences (ARSs) annotated in the Saccharomyces Genome Database: ARS102*–*ARS104, ARS111, and ARS112 ^39^. Two RNA elements described as nonessential were also affected by these design changes: deletion of the *EFB1* intron removed the snoRNA *SNR18*, and recoding of *DRS2* altered the sequence of the overlapping non-coding RNA *HRA1* on the opposite strand, potentially disrupting *HRA1* function ^40^. Both chromosomes were also designed to lack the introns in *SNC1*, *EFB1*, and *TFC3*—the only protein-coding genes on Chromosome I that contain introns.

The resulting whole-chromosome designs contained 69 verified and two uncharacterized open reading frames (ORFs). All 71 were recoded in the Wobble design, whereas 66 verified ORFs were recoded in the Eubayanus design. The remaining three verified ORFs (*DEP1*, *SNC1*, *YAT1*) and two uncharacterized ORFs (*YAL037C-A* and *YAR035C-A*) were retained without recoding in the Eubayanus design because their counterparts were not annotated in the *S. eubayanus* reference genome. Both designs also retained the remaining two native Chromosome I tRNA genes (*TRN1* and *TGA1*, encoding proline and alanine tRNAs, respectively) and six annotated ARSs (ARS105–ARS110). The 14 dubious ORFs on native Chromosome I were not specifically targeted for recoding, but 13 were altered or removed because they overlapped recoded genes on the opposite strand or lay within deleted regions.

We placed *HIS3*, *LEU2*, and *KanMX* at distinct locations throughout each design to help select for complete assemblies (Supplementary figures S11, S12). A CEN/ARS cassette linked to *KanMX* was positioned at the native Chromosome I centromere locus between *TFC3* and *NUP60* (Figure 2A). Each design was then divided in silico into 55 synthetic DNA fragments, excluding vector components. Fragment lengths ranged from 1,800 to 3,150 bp (mean: 2,920 bp; median: 3,100 bp; Supplementary tables S1, S2).

**Figure 2.**
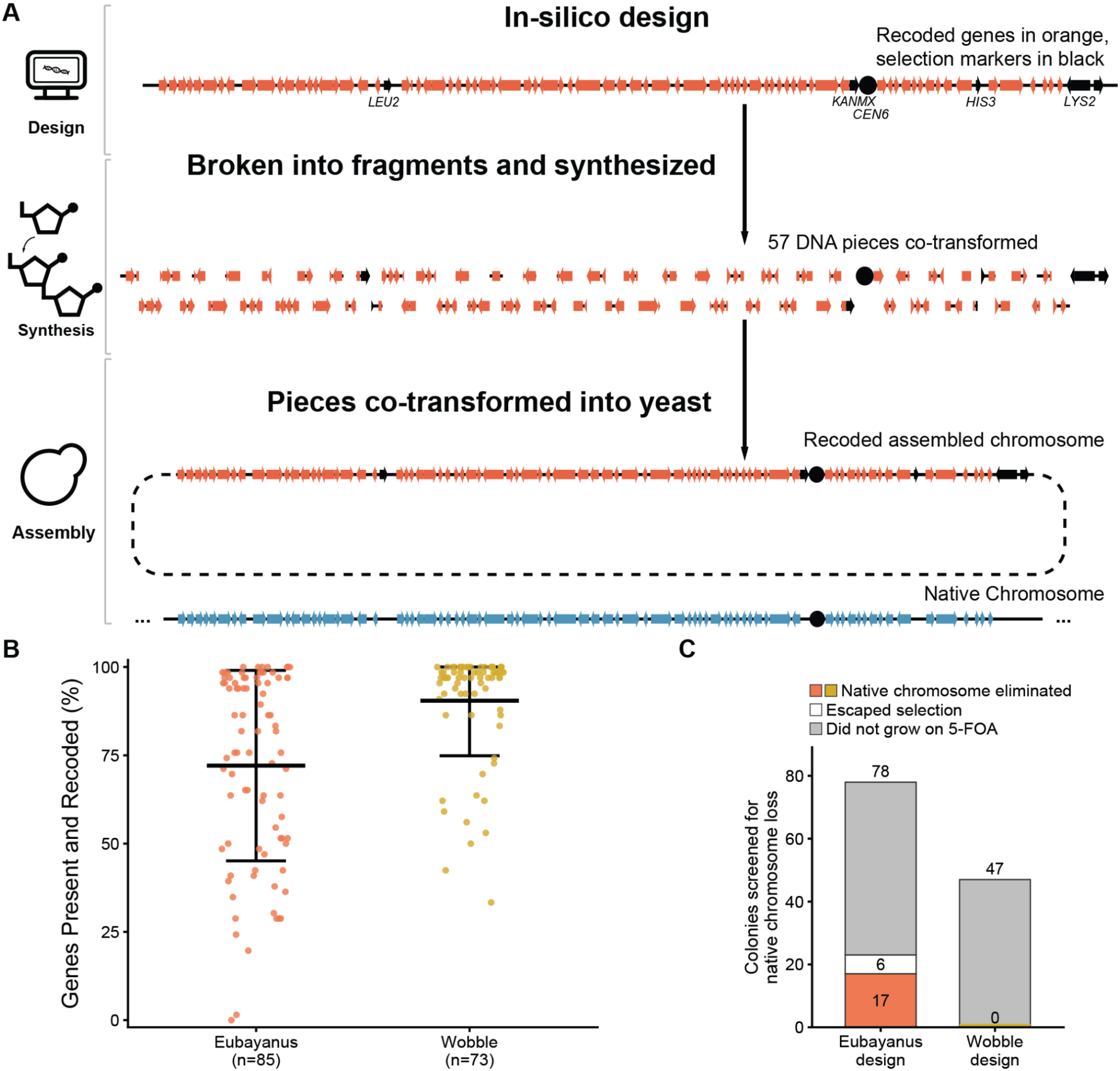
Single-transformation assembly and functional replacement of Chromosome I. **A.** Schematic of the design and assembly of a synonymously recoded Chromosome I from 57 DNA pieces in a single transformation. Orange represents recoded coding sequences, while blue represents coding sequences on native Chromosome I in the recipient cell. **B.** Assembly completeness, measured as the percentage of 66 assayed genes present and recoded. Each point represents one colony with sufficient sequencing data (Eubayanus, *n* = 85; Wobble, *n* = 73). Central and outer lines indicate the mean and ±1 SD, respectively; the upper SD line was capped at 100% for Wobble. **C.** Outcomes of native-chromosome elimination following galactose-induced centromere destabilization and counterselection on 5-fluoroorotic acid (5-FOA). All colonies recovered on galactose-containing assembly plates were tested. Of the 78 Eubayanus colonies tested, 17 showed sequencing-confirmed loss of native Chromosome I (red), six grew on 5-FOA but retained the native chromosome (white), consistent with escape from counterselection, and 55 did not grow on 5-FOA (gray). None of the 47 Wobble colonies grew on 5-FOA (gray).

### Recoded Chromosome I designs assemble in single transformations

To assemble these designs, we combined the 55 synthetic fragments with two vector pieces. One carried the CEN/ARS elements required for maintenance as a YAC and part of *LYS2*. The other carried BAC copy-control elements and an overlapping portion of *LYS2*. Recombination through the shared *LYS2* sequence was expected to reconstitute the complete gene (Supplementary figures S11, S12). Each piece also contained homology to one end of the recoded chromosome and elements for potential future chromosome linearization.

The recipient was a BY4742 derivative whose native Chromosome I carried *URA3* for counterselection and the *GAL1* promoter near the centromere. Galactose-induced transcription through the centromere promoted native-chromosome destabilization and loss during cell division ^8,41^. For each design, all 57 DNA molecules were co-transformed into this strain in a single lithium acetate transformation, without serial construction of intermediate assemblies (Figure 2A). Most fragments were used without prior PCR amplification. Half of the recovered cells from each transformation were plated on dextrose-containing medium, which did not induce native-chromosome destabilization. The other half were plated on galactose-containing medium to induce destabilization. The resulting assemblies were circular, and linearization was not attempted in this study.

We screened 96 Eubayanus and 75 Wobble transformants by Illumina whole-genome sequencing, using the proportion of Chromosome I genes that were present and carried the intended recoding as an initial measure of assembly completeness. Some transformants contained native sequence in place of recoded genes or lacked the corresponding regions. Candidate complete assemblies, with recoded sequence detected at all assayed genes, in which all assayed genes were present and carried the intended recoding, were identified in 7 of 85 (8%) Eubayanus and 20 of 73 (27%) Wobble transformants(Supplementary table S2). Among incomplete assemblies, the mean proportion of assayed genes meeting both criteria was 69.6% for Eubayanus and 86.9% for Wobble (Figure 2B). Oxford Nanopore long-read sequencing provided structural confirmation of chromosome-scale assembly in several of these candidates (Supplementary figure S14).

The complete assemblies were not sequence-perfect: for example, all seven Eubayanus candidates contained large deletions within *FUN30*. Across the 27 candidate complete assemblies, Illumina sequencing identified 5–34 sequence errors per assembly relative to the intended designs. The seven Eubayanus candidates had 7–30 errors (mean: 14.7; median: 11), whereas the 20 Wobble candidates had 5–34 errors (mean: 16.2; median: 15.5). These errors comprised single-nucleotide substitutions (60.4%) and insertions or deletions (39.6%). Overall, the density of called sequence differences was approximately one per 9.5 kb of assembled sequence (Supplementary table S3). Oxford Nanopore long-read sequencing provided structural confirmation of chromosome-scale assembly in several candidates.

Two observations suggested that some copies of the supplied synthetic DNA fragments already carried errors before assembly in yeast. First, across the two designs, 52.2% of errors recurred in at least one-third of the clones of a given design (Supplementary table S4). Second, for the fragment containing *FUN30*, size analysis of the vendor-supplied DNA revealed two bands, suggesting that the fragment was supplied as a mix of both full-length copies and shorter copies carrying the deletion (Supplementary figure S13).

Thus, both recoding schemes supported whole-chromosome assembly from synthetic DNA fragments in a single transformation per design. The results also implicate input-fragment quality as a source of sequence errors.

### The Eubayanus design supports chromosome replacement and growth

Recovering a complete recoded chromosome establishes that it can be assembled, but not that it can replace its native counterpart. We therefore tested whether the recoded chromosomes could sustain viability as the sole copy of Chromosome I after induced loss of the native chromosome. Galactose induced native-centromere destabilization during colony growth on the assembly plates. All 78 Eubayanus and 47 Wobble colonies were transferred to medium containing 5-fluoroorotic acid (5-FOA) to select for loss of the *URA3*-marked native Chromosome I. Of these, 23 Eubayanus colonies grew on 5-FOA, whereas no Wobble colonies did. Sequencing confirmed loss of native Chromosome I in 17 of the 23 Eubayanus survivors examined (Figure 2C). Thus, the Eubayanus design could function as the sole Chromosome I, whereas no Wobble replacement strains were recovered in this initial screen.

Following this initial screen, we selected the euploid strain EubE2 for detailed sequence validation and growth analysis. EubE2 was among the Eubayanus strains with the fewest sequence differences relative to the intended design (Supplementary figure S14). Of its eight sequence differences, four were SNPs in nonessential genes: synonymous substitutions in *PSK1* and *SWH1* and nonsynonymous substitutions in *BDH2* and *KIN3*. Of the four indels, three affected coding regions of nonessential genes, and the fourth was a one-base deletion in the intergenic region between *EFB1* and *VPS8* (Supplementary table S5).

We compared EubE2 growth with that of BY4742 carrying a plasmid containing the same selectable markers as the recoded chromosome. In minimal medium, EubE2 had a doubling time that was not distinguishable from BY4742 (95% CI 0.88-1.06, Welch’s t-test P = 0.43) (Figures 3A,B). Colony size on minimal agar medium at 30°C also did not differ significantly (95% CI 0.95-1.10, Welch’s t-test P=0.51) (Figure 3C). Thus, EubE2 supported growth without a detectable defect under the examined conditions.

**Figure 3.**
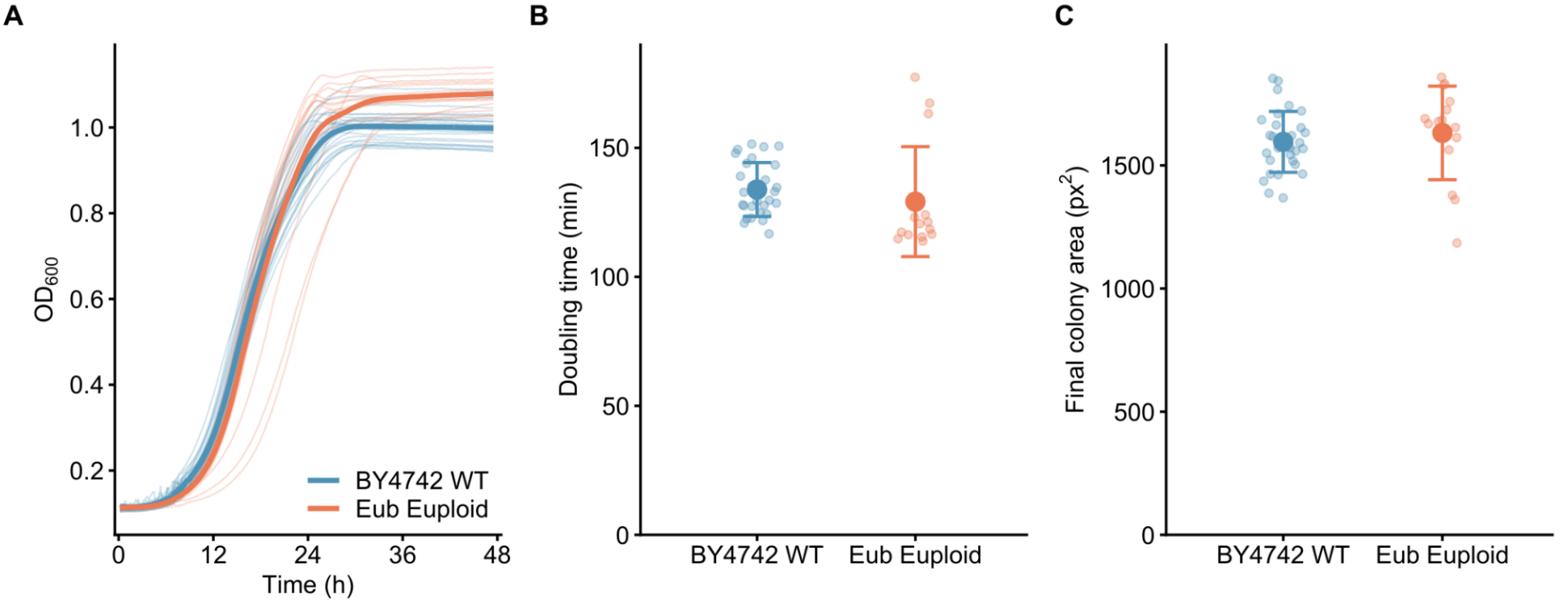
Euploid cells carrying Eubayanus-recoded Chromosome I show growth comparable to the BY4742 control in liquid and on solid media. **A.** Liquid growth curves for the euploid strain EubE2, carrying the Eubayanus-recoded chromosome as its sole Chromosome I, and a BY4742 control carrying a plasmid with the same selectable markers. Thin lines represent individual cultures and thick lines represent the means of all cultures for a given genotype: EubE2, orange (*n* = 15); BY4742, blue (*n* = 28). **B.** Doubling times calculated from the growth curves in **A**. Points represent individual cultures; mean doubling times were 129.2 minutes for EubE2 and 133.8 minutes for BY4742. The difference was not significant (two-sided Welch’s *t*-test, *P* = 0.434). **C.** Colony areas on solid medium. Points represent individual colonies (EubE2, *n* = 15; BY4742, *n* = 30). Colony areas did not differ significantly between strains (two-sided Welch’s *t*-test, *P* = 0.509). In **B** and **C**, large points and error bars indicate means ±1 SD.

### Wobble aneuploid strains show growth defects and discordant RNA and protein changes

We investigated why the Wobble design did not yield native-chromosome replacements. Some assembled Wobble chromosomes matched the intended design at every essential gene. However, the design itself contained an error in the essential gene *TFC3*, which was predicted to encode a protein truncated by 22 amino acids (Supplementary figure S15). To test whether supplying an intact copy could enable native-chromosome replacement, we introduced a plasmid carrying Eubayanus-recoded *TFC3* into a Wobble strain with few differences from the intended design (Supplementary figure S15). We chose this allele because it lacked the truncation, supported viability in Eubayanus euploids, and could be distinguished from native *TFC3* by its nucleotide sequence. Hundreds of colonies grew on medium that induced native-centromere destabilization, but only three survived subsequent counterselection. All three survivors were aneuploid, so *TFC3* supplementation did not yield a euploid replacement under the conditions tested (Supplementary figure S16).

We next compared growth in two strains carrying complete Wobble chromosomes alongside native Chromosome I with that of BY4742 carrying a plasmid containing the same selectable markers. Both Wobble strains grew more slowly than BY4742 (Figures 4A,B). Mean doubling times in minimal liquid medium were 294.4 and 221.3 minutes for Wobble aneuploids 1 and 2, respectively, compared with 140.7 minutes for BY4742 (two-sided Welch’s *t*-tests, Holm-adjusted *P* = 3.56 × 10⁻¹¹ and 1.34 × 10⁻⁶, respectively). Colony area on agar at 30°C was also lower in both Wobble strains, averaging 0.28 and 0.30 times that of BY4742, respectively (95% CIs, 0.26–0.31 and 0.28–0.33; Holm-adjusted *P* = 6.3 × 10⁻²¹ and 8.7 × 10⁻²¹; Figure 4C).

**Figure 4.**
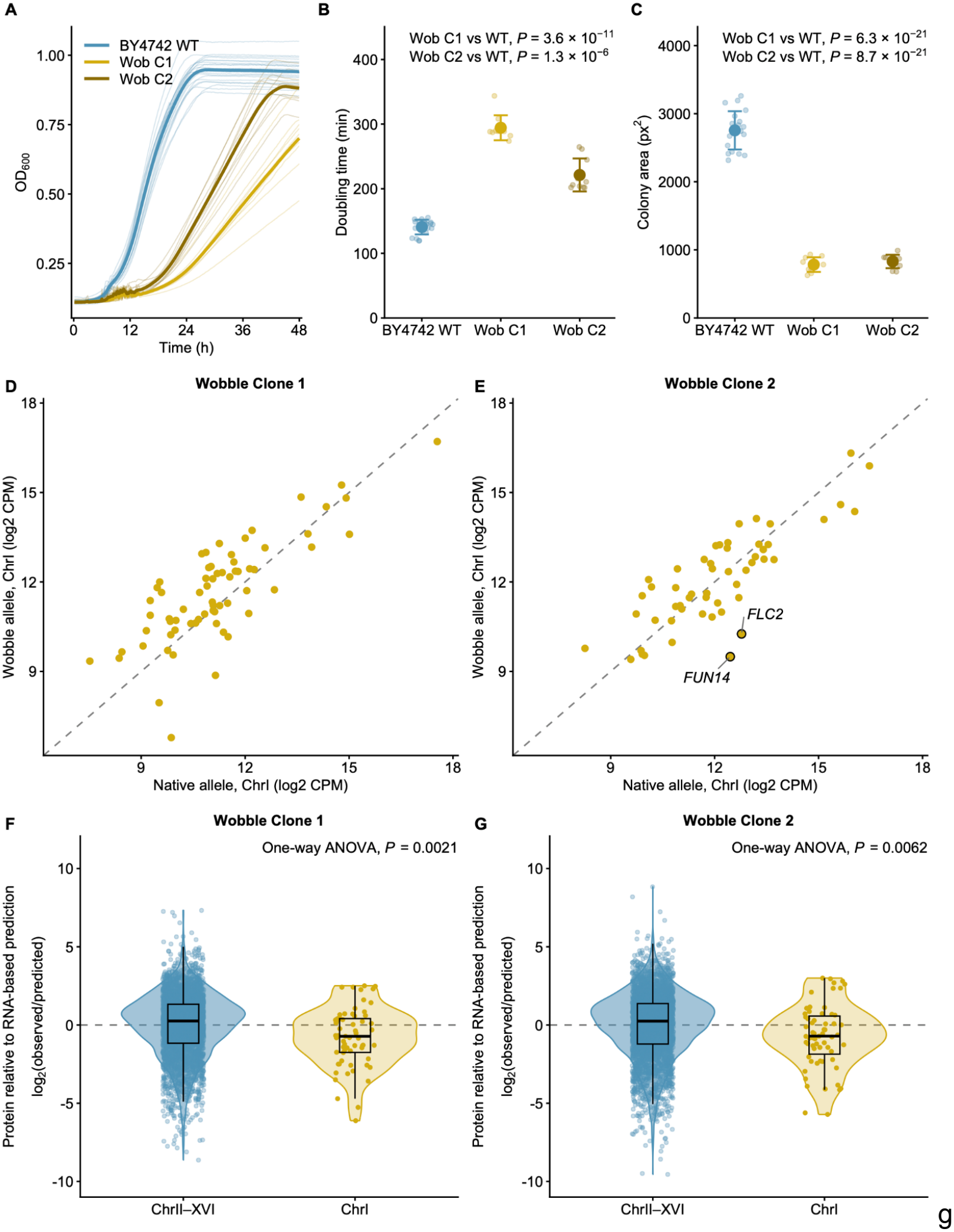
Wobble aneuploids show reduced growth and lower-than-predicted Chromosome I protein abundance despite few allele-specific RNA differences. **A.** Growth curves for Wobble clones 1 and 2 (10 cultures each; light and dark gold, respectively) and the BY4742 control carrying a plasmid with matching selectable markers (20 cultures; blue). Thin lines represent individual cultures’ growth and thick lines represent the mean growth of all cultures for a given genotype. **B.** Points represent doubling times calculated from individual cultures in **A**; large points and error bars indicate means ±1 SD (BY4742, 140.7 min; Wobble clone 1, 294.4 min; Wobble clone 2, 221.3 min). Each Wobble strain was compared with the same BY4742 control group using two-sided Welch’s *t*-tests, with a Holm correction. **C.** Colony areas on solid medium (BY4742, *n* = 20; each Wobble clone, *n* = 10). Points represent individual colonies. Comparisons used the same tests as in **B**, with a Holm correction. **D -E**. Native versus recoded allele RNA abundance in Wobble clone 1 (D; 66 genes) and clone 2 (E; 53 genes). Points represent genes. The dashed line indicates equal RNA abundance; black outlines and labels indicate significant allele-specific differences (edgeR quasi-likelihood tests; Benjamini–Hochberg FDR ≤ 0.05). Plotted values are log₂ counts per million (CPM). **F -G.** Violin plots show protein abundance relative to RNA-based predictions in Wobble clone 1 **F** and clone 2 **G** for Chromosome I genes (yellow) and genes on Chromosomes II–XVI (blue). Residuals were calculated as observed minus predicted log₂ protein abundance, using regression models fitted to genes on Chromosomes II–XVI. Boxplots show median residuals and whiskers based on 1.5 × the interquartile range. Mean residuals between the two chromosome groups within each clone were compared using one-way ANOVA (clone 1: *F*(1, 3825) = 9.46; clone 2: *F*(1, 3849) = 7.49).

We then examined whether Wobble alleles had lower RNA abundance than their native counterparts. Sequence differences allowed us to compare native and Wobble transcript abundances within the same aneuploid cells and thus in a shared genetic and environmental context. Among assayed Chromosome I protein-coding genes, we detected no significant allele-specific expression differences in Wobble aneuploid 1; Wobble aneuploid 2 showed lower RNA abundance from the Wobble alleles of two nonessential genes, *FLC2* and *FUN14* (edgeR quasi-likelihood tests, Benjamini–Hochberg false-discovery rate [FDR] ≤ 0.05; Figures 4D,E). These results provided little evidence for widespread reductions in RNA abundance from the Wobble alleles under the conditions assayed (Supplementary table S6).

To assess whether RNA abundance was reflected in protein abundance, we performed quantitative mass spectrometry on Wobble-bearing strains. For each Wobble clone, we used the relationship between RNA and protein abundance for genes on chromosomes II–XVI to predict Chromosome I protein abundance from the combined RNA abundance of native and Wobble alleles. For the 63 Chromosome I genes with both RNA and protein measurements in each clone, observed protein abundances tended to fall below these predictions (Figures 4F,G). The protein measurements could not distinguish native from Wobble allele contributions because their products share peptide sequences.

Poor growth, limited allele-specific RNA differences, and lower-than-predicted Chromosome I protein abundance together suggest that post-transcriptional effects could contribute to the Wobble phenotypes. Chromosome I contains 13 annotated essential genes and one quasi-essential gene; insufficient abundance of one or more of their products could contribute to replacement failure.

### The Eubayanus design shows widespread RNA and protein changes without a detectable growth defect

Having established that EubE2 showed no detectable growth defect under the conditions tested, we examined expression from its recoded Chromosome I relative to a BY4742 control carrying the native chromosome. Expression changes on Chromosome I were strongly biased toward increased RNA abundance compared to BY4742: 43 genes showed increased expression and 3 showed reduced expression (Benjamini–Hochberg FDR ≤ 0.05) (Figure 5A). These increases occurred despite the recoded chromosome being present in a single copy, like the other chromosomes. We also observed a broader cellular response, with 785 genes differentially expressed across the remaining 15 nuclear chromosomes and the mitochondrial genome, including 389 with increased expression and 396 with reduced expression (Figure 5A; Supplementary table S7).

**Figure 5.**
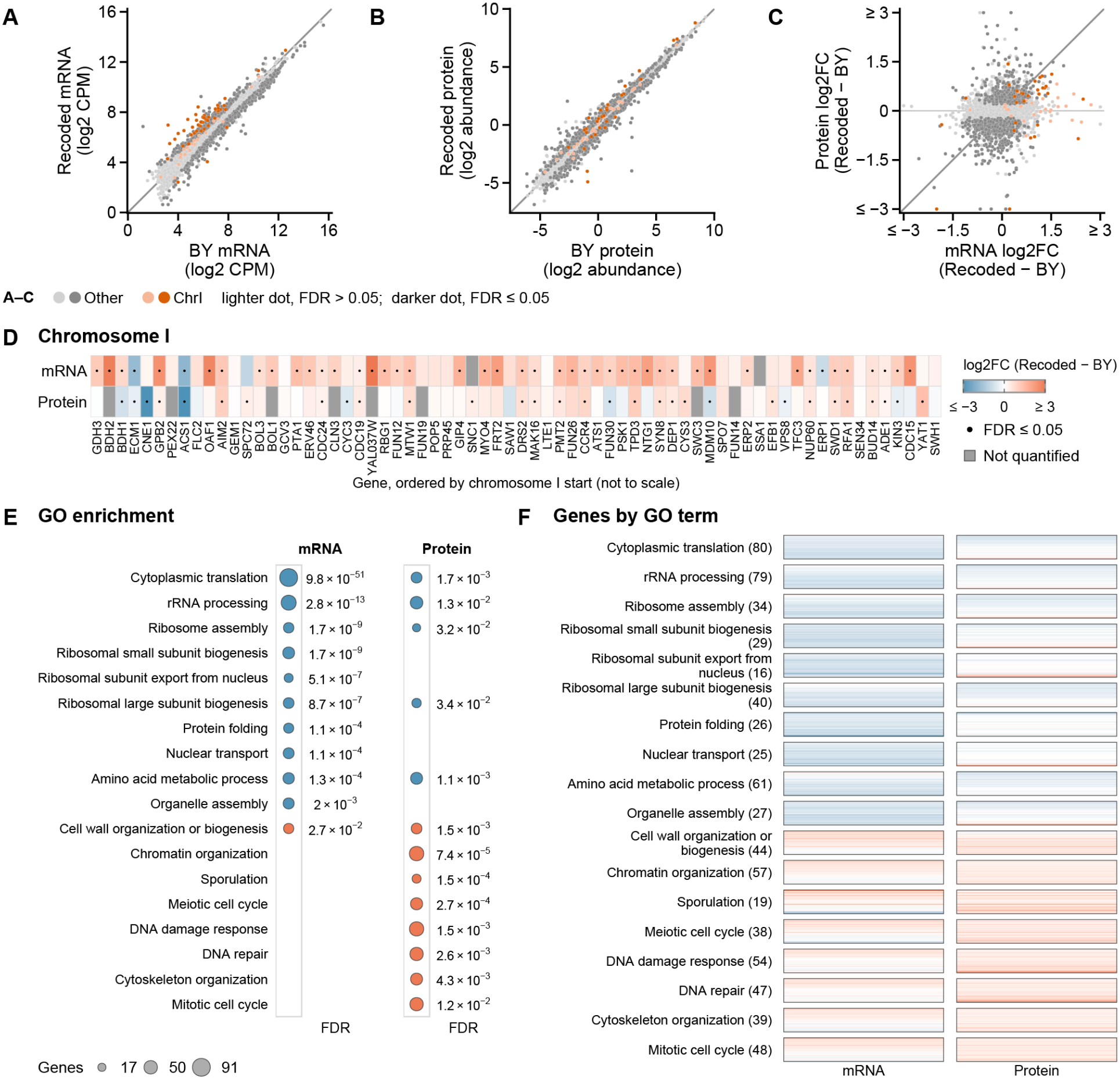
RNA and protein changes in the Eubayanus euploid suggest partial buffering of recoded Chromosome I overexpression. **A.** Genome-wide RNA expression of each gene in BY4742 is plotted against the Eubayanus euploid, with Chromosome I genes shown in orange. All reported FDRs in this figure use Benjamini–Hochberg correction. Opaque points represent genes with an FDR ≤ 0.05 between genotypes. Genome-wide RNA abundance in the Eubayanus euploid EubE2 (y-axis) versus the BY4742 control (x-axis), expressed as log₂ counts per million (CPM). Each point represents a gene; Chromosome I genes are orange and other genes are gray. Darker points indicate differential RNA abundance between strains (FDR ≤ 0.05). Diagonal lines in **A–C** indicate equality. **B.** Genome-wide protein abundance plotted as in **A**, using normalized log₂ abundances. Darker points indicate differential protein abundance at FDR ≤ 0.05. **C.** mRNA and protein log₂ fold changes in EubE2 relative to BY4742, with RNA on the x-axis and protein on the y-axis. Colors are as in **A**, and dark points indicate differential protein abundance at FDR ≤ 0.05. **D.** A heatmap of RNA and protein log₂ fold changes for 68 Chromosome I genes, ordered by chromosomal position. Orange and blue indicate increased and decreased abundance relative to BY4742, respectively. Gray indicates unquantified measurements, and dots indicate FDR ≤ 0.05. **E.** Enrichment of yeast biological-process Gene Ontology (GO)-slim terms among genes with increased or decreased RNA or protein abundance in EubE2. Circles indicate significant enrichments (FDR ≤ 0.05), with size indicating the number of genes contributing to each enrichment. Orange and blue indicate enrichment among genes with increased and decreased abundance, respectively. Adjacent values show FDRs from one-sided hypergeometric tests, with Benjamini–Hochberg correction applied separately for each assay. **F.** RNA and protein log₂ fold changes for individual genes grouped by GO term. Corresponding RNA and protein measurements are aligned horizontally, with colors as in **D**.

We next compared EubE2 with the BY4742 control using quantitative mass spectrometry to determine how these RNA changes were reflected in protein abundance. Genome-wide, 848 proteins differed in abundance in the recoded strain, including 425 with increased abundance and 423 with reduced abundance (BH FDR < 0.05; Figure 5B). Among proteins encoded on the recoded Chromosome I, 22 showed higher and 9 showed lower abundance (Supplementary table S7).

We then compared RNA and protein fold changes for genes quantified by both assays (Figure 5C). For the 58 Chromosome I genes with both RNA and protein measurements, the median log₂ fold change was +0.95 for RNA but +0.19 for protein. Gene-level comparisons along Chromosome I showed that RNA increases were not consistently accompanied by protein increases (Figure 5D). This smaller shift at the protein level is consistent with partial buffering of the effects of the chromosome-specific increase in RNA abundance.

Gene Ontology (GO) analysis identified the cellular processes associated with these changes (Figure 5E). The six strongest RNA-level enrichments occurred among genes with reduced RNA abundance and involved translation or ribosome production: cytoplasmic translation (FDR = 5.8 × 10⁻⁵¹), rRNA processing (FDR = 8.1 × 10⁻¹³), ribosomal small subunit biogenesis (FDR = 1.5 × 10⁻⁹), ribosome assembly (FDR = 1.5 × 10⁻⁹), ribosomal subunit export from nucleus (FDR = 4.6 × 10⁻⁷), and ribosomal large subunit biogenesis (FDR = 7.6 × 10⁻⁷; Supplementary table S8).

The broader reduction in expression of translation-related genes was also evident at the protein level (Figure 5E). Proteins with reduced abundance were enriched for amino acid metabolic process (FDR = 1.1 × 10⁻³), cytoplasmic translation (FDR = 1.7 × 10⁻³), rRNA processing (FDR = 1.3 × 10⁻²), ribosome assembly (FDR = 3.2 × 10⁻²), and ribosomal large subunit biogenesis (FDR = 3.4 × 10⁻²). Proteins with increased abundance showed a different set of enrichments: chromatin organization (FDR = 7.4 × 10⁻⁵), sporulation (FDR = 1.5 × 10⁻⁴), meiotic cell cycle (FDR = 2.7 × 10⁻⁴), DNA damage response and cell wall organization or biogenesis (both FDR = 1.5 × 10⁻³), DNA repair (FDR = 2.6 × 10⁻³), cytoskeleton organization (FDR = 4.3 × 10⁻³), and mitotic cell cycle (FDR = 1.2 × 10⁻²; Supplementary table S8).

Profiles of individual genes grouped by GO term illustrated shared decreases in translation- and ribosome-related transcripts and proteins, alongside differences between the RNA and protein responses in other categories (Figure 5F). EubE2 therefore exhibited increased RNA abundance from recoded Chromosome I, a smaller overall increase in the corresponding proteins, and reduced expression of translation-related genes at both RNA and protein levels. These patterns are consistent with a compensatory cellular response that could limit the protein-level consequences of Chromosome I overexpression and help maintain growth similar to BY4742.

## Discussion

Here, we show that synonymous recoding enables de novo assembly of synthetic yeast chromosomes in the presence of their native counterparts. Two Chromosome I designs were each assembled from synthetic fragments in a single transformation, and the Eubayanus design could replace native Chromosome I. This extends yeast’s DNA assembly capability to extensively rewritten versions of its own chromosomes, potentially accelerating tests of how chromosome-scale sequence changes affect cellular function.

The junction-level results support a practical design principle: assembly overlaps should be identical between adjacent synthetic fragments but divergent from the corresponding native sequence ^22^. Synonymous recoding creates this distinction within coding regions without adding adapters at internal junctions. Most intergenic DNA retained native homology, indicating that successful assembly did not require eliminating all potential sites of competing recombination. Future designs might therefore concentrate recoding around fragment junctions to reduce the overall extent of recoding, although this possibility remains to be tested.

The recoding schemes exposed distinct constraints on assembly and function. At the 30-kb scale, Max assembled but yielded no strains carrying the recoded segment without an intact native copy. Among the other designs, Paradoxus yielded only one complete assembly among 98 candidates and was not pursued further because of its low recovery frequency. The Eubayanus and Wobble designs supported both assembly at practically useful frequencies and native-segment replacement, so we extended these schemes to whole-chromosome designs. At whole-chromosome scale, both designs assembled, but only Eubayanus yielded replacement strains under the conditions tested. These outcomes highlight the need to test both assembly and function at the intended scale, rather than assuming that a recoding scheme validated in one segment will support viability when applied across a chromosome. Context-dependent constraints on synonymous recoding have also been identified in bacterial genomes ^14,29^. Nevertheless, the success of the Eubayanus scheme provides a practical starting point for designing and assembling additional synthetic yeast chromosomes.

The Wobble expression measurements revealed a mismatch between RNA and protein abundance but did not establish the cause of replacement failure. Allele-specific analysis provided little evidence for widespread reductions in RNA abundance from Wobble alleles, yet Chromosome I proteins were generally less abundant than predicted from the combined RNA abundance of native and recoded alleles. Because native and recoded proteins share peptide sequences, these measurements cannot resolve the contributions of the two alleles to protein abundance ^24,25^. Insufficient abundance of essential proteins is therefore a plausible explanation for replacement failure, although other factors may also contribute.

The euploid strain EubE2 showed no detectable growth defect under the conditions tested, despite widespread differences in RNA and protein abundance relative to the native-chromosome control. Many genes on its single recoded Chromosome I had elevated RNA abundance, but the increase was smaller overall at the protein level. These changes coincided with reduced expression of translation- and ribosome-related genes at both RNA and protein levels. This pattern is consistent with a compensatory response that could buffer the protein-level effects of Chromosome I overexpression and help maintain growth, but the causal role of the broader expression changes remains untested. Post-transcriptional buffering of differences in RNA abundance has also been observed between yeast species ^42^. Growth measurements alone therefore do not capture the full biological consequences of chromosome redesign.

These findings also highlight the distinction between molecular consequences and fitness effects when interpreting synonymous variation in nature. Naturally occurring synonymous divergence could contribute to regulatory differences whose effects on growth are buffered by cellular responses. However, our experiments combined thousands of substitutions in the *S. cerevisiae* genome, alongside other sequence changes, and did not establish the effects of individual variants in their native backgrounds or whether selection favored them. Nor does the Eubayanus result establish that naturally observed substitutions are generally better tolerated than synthetic alternatives selected without reference to natural variation: the schemes differed in the number, distribution, and identity of substitutions and in which genes were recoded.

Single-transformation assembly avoids serial construction of intermediate molecules, but synthetic-fragment quality remains a practical constraint. Recurrent sequence differences across assemblies and evidence of heterogeneous input fragments suggest that many errors preceded transformation. Higher-fidelity or sequence-verified clonal input DNA could reduce the screening and correction needed to recover chromosomes with the intended sequence, making alternative designs easier to build and compare. Higher upfront DNA costs may therefore be justified if they reduce the total time and expense required to obtain a sequence-perfect chromosome.

This study establishes the feasibility of using synonymous recoding to assemble synthetic yeast chromosomes de novo in a single transformation. Assembling complete, computationally specified chromosomes from synthetic fragments could enable systematic comparisons of designs that differ in sequence, content, organization, or regulation. Such experiments could test chromosome-scale hypotheses using both successful and unsuccessful designs. Synonymous recoding thus provides both an assembly strategy and a platform for investigating how chromosome-scale changes affect cellular function.

## Materials and methods

### Transformation protocols

All bacterial transformations were performed by electroporation using TransforMax EPI300 electrocompetent cells and a Gene Pulser Xcell Microbial System (Bio-Rad). Cells were electroporated in 2-mm cuvettes at 2.5 kV or 1-mm cuvettes at 1.8 kV, with a capacitance of 25 µF and resistance of 200 Ω for both settings. Cells were recovered in LB broth for 1 h at 37°C before plating on selective medium.

Yeast were electroporated using a Gene Pulser Xcell Microbial System (Bio-Rad) in 4-mm cuvettes at 2.5 kV or 1-mm cuvettes at 1.5 kV, with a capacitance of 25 µF and resistance of 200 Ω for both settings.

Yeast were also transformed using the lithium acetate (LiAc)/single-stranded carrier DNA/polyethylene glycol (PEG) method ^43^. Premixed DNA and water were added to the cells first, followed by a premixed solution of PEG, LiAc, and salmon sperm carrier DNA.

For both yeast transformation methods, cultures were inoculated at OD₆₀₀ = 0.10–0.15 and grown to OD₆₀₀ = 0.5, with incubation times adjusted for differences in growth rate. Cells were recovered overnight at 30°C in a 1:1 (v/v) mixture of YPD and 1 M sorbitol before plating on selective medium.

### Preparation of in vitro gRNAs for CRISPR/Cas9-mediated deletions

All guide RNAs (gRNAs) used for CRISPR–Cas9 experiments were synthesized by in vitro transcription ^8,44^. Double-stranded DNA templates were generated by PCR fusion of two single-stranded oligonucleotides encoding the tracrRNA and target-specific crRNA sequences. Templates were purified using the DNA Clean & Concentrator-5 kit. Each 20-µL transcription reaction contained 150 ng of purified template, 10 µL of 2× RiboMAX buffer, and 2 µL of T7 Express enzyme from the T7 RiboMAX Express Large Scale RNA Production System (Promega), with water added to the final volume. Reactions were incubated at 37 °C for ≥4 h. The DNA template was then digested by adding 2 µL of DNase and incubating for a further 18 min at 37 °C. The resulting gRNAs were purified using the RNA Clean & Concentrator-5 kit (Zymo Research) and stored at −20 °C until use.

### Yeast strains, bacterial strains, and culture conditions

Experiments were performed in *Saccharomyces cerevisiae* BY4742 (*MATα his3Δ1 leu2Δ0 lys2Δ0 ura3Δ0*) or derivatives of this strain ^45^. For all segment and whole-chromosome designs other than Max, we used a derivative carrying *can1Δ0::TDH3pr-SpCas9-SV40 NLS-ADH1t*. To enable native Chromosome I elimination, we introduced *URA3* and the *GAL1* promoter between *TFC3* and *CEN1* on the native Chromosome I in this strain ^8,41^. Guide RNAs targeting this region were cotransformed with the repair template. Transformants were selected on medium lacking uracil and screened for integration by PCR. *Escherichia coli* EPI300 was used to propagate recovered BAC/YAC assemblies.

Yeast were cultured in yeast extract–peptone–dextrose (YPD) or synthetic complete (SC) medium with the appropriate nutrient omissions and drug supplements. Bacterial transformants were selected on LB medium containing chloramphenicol. *E. coli* were cultured at 37° shaking for growth and induction was done overnight in LB agar according to the induction protocol for TransforMax EPI300 from Biosearch Technologies.

### Computational design of the maximally recoded chromosome segment

A 30,049-bp segment of Chromosome I (coordinates 31,267–61,315) extending from *GDH3* through *PTA1* was selected for segment-scale recoding. The segment contains 17 protein-coding genes, including the essential gene *PTA1*. Reference sequences and coding-sequence annotations were obtained from the *S. cerevisiae* S288C reference genome in the Saccharomyces Genome Database (release R64.3.1) ^39^. The designs were generated using Python.

Coding sequences were extracted according to their annotated strand and reading frame. For the Max design, each codon was replaced according to a predefined substitution table that maximized nucleotide differences while preserving the encoded amino acid ^36^. Ties were resolved by selecting the codon whose usage frequency was closest to that of the native codon ^46^. The recoded DNA sequences were then incorporated into the chromosome sequence at their original positions and orientations.

The annotated design was imported into Benchling and manually divided into 21 fragments for synthesis by Twist Bioscience. Fragment boundaries were selected to keep fragment lengths at approximately 1.8 kb or less and to place overlaps of approximately 200 bp within recoded coding regions. Three intergenic sequence modifications were introduced to meet DNA-synthesis requirements (deleted nucleotides are highlighted below). A 15-adenine tract (AGTACGATTGACCAAGTCAGAAAAAAAAAAAAA**AA**GGAACTAAAAAAAGTTTTAA) at position 990 of fragment 3 was shortened by two nucleotides to 13 bp. A 16-thymine tract (CTGTTTCTTTTTTTTTTTTT**TTT**CGCGCGACTACTCAGCCATC) at position 852 of fragment 10 was shortened to 13 bp. A 58-bp AT-rich sequence (ATAACATGGTTTTAGCTTAG**TTTTATTTTATTTTTTATATATCTGGATGTATACTATTATTGAAAAACTTCATTAATA**GTTACAACTTTTTCAATATC) at position 328 of fragment 5 was deleted. These changes did not alter annotated protein sequences.

Fragment ends contained primer-binding sequences for PCR amplification and BspQI or PaqCI recognition sites for removal of these sequences. The outer ends of the first and last fragments also contained 150 bp of homology to the capture vector; 100-bp synthetic sequences reserved for assembly with other segments, a step not performed in this study; and I-SceI recognition sites for potential excision of the assembled segment from the vector.

### Assembly, screening, sequencing, and testing of the Max segment

Each of the 21 synthetic DNA fragments was resuspended in water. The pASC1 vector was linearized by digestion with I-SceI and purified using the Zymo Research DNA Clean & Concentrator kit ^8^. Before each transformation, 50 ng of each synthetic fragment and 250 ng of linearized pASC1 were mixed together. The DNA mixture was introduced into BY4742 by electroporation, and transformants were selected on SC medium lacking uracil.

Twelve transformants were screened by colony PCR across the junction between fragments 10 and 11. Five yielded PCR products and were screened at three additional junctions: pASC1/fragment 1, fragments 4/5, and fragments 16/17. Four yielded the expected products at all three junctions. Colony 1 produced faint or no bands but was retained because the PCR results were considered potential false negatives.

Plasmid DNA was isolated from all five candidates using the Zymoprep Yeast Plasmid Miniprep I kit and introduced into *E. coli* EPI300 by electroporation. Cells were plated on LB agar containing chloramphenicol and incubated at 37°C until colonies grew. The sample from colony 2 yielded no bacterial colonies and was excluded from further analysis. Bacterial colonies were inoculated into LB broth containing chloramphenicol and grown overnight. The next day, 5 mL of each overnight culture was transferred to 45 mL of fresh medium, and high-copy plasmid replication was induced. Plasmid DNA was recovered from each culture using the Zymo Plasmid Midiprep kit. Recovered plasmids were checked for the expected insert size by diagnostic restriction digestion with Acc65I and I-SceI. Plasmid DNA was then normalized to equal concentrations and pooled.

The four plasmids were pooled under a single barcode using the Oxford Nanopore Native Barcoding Kit V14 (SQK-NBD114.24) and sequenced on a MinION with a FLO-MIN114 flow cell. Reads were basecalled using Oxford Nanopore’s Guppy basecaller and aligned to the Max segment reference using minimap2 ^47^. We generated pileups and coverage plots in R using the Rsamtools(), dplyr(), and ggplot2() libraries.

We tested whether Max could replace the native *GDH3–PTA1* segment by attempting its deletion in the strain derived from colony 1. We electroporated cells with 1 µg each of gRNA mixtures targeting *GDH3* and *PTA1* and a *NatMX* repair cassette flanked by sequences homologous to the segment boundaries. Two repair templates with alternative homology-arm configurations were tested in separate transformations. All eight colonies screened by PCR (four per transformation) retained native sequence and were positive for the *GDH3*–*NatMX* integration junction. No strains carrying the Max segment without an intact native copy were recovered.

### Computational design of the alternative recoded segments

The Paradoxus, Eubayanus, and Wobble designs were generated for the same Chromosome I segment and retained the synthesis-related intergenic modifications introduced in Max.

For the Paradoxus and Eubayanus designs, reference coding sequences were obtained from the annotated Chromosome I records for *S. paradoxus* CBS432 (GenBank accession CP020242) and *S. eubayanus* FM1318 (GenBank accession CM003582) ^48,49^. The proteins encoded by these reference sequences were aligned to the corresponding *S. cerevisiae* proteins using the Needleman–Wunsch global alignment algorithm implemented in Python, with a match score of +1, a mismatch score of −1, and a linear gap penalty of −1 ^50^. The top-scoring alignment for each pair was used to identify conserved amino acid positions. At these positions, native codons were replaced with the corresponding synonymous codons from the source species. We generated the designs in Python.

The Wobble design introduced synonymous changes at third codon positions only when the original and replacement codons were decoded by the same tRNA. *BOL1* and *BOL3* were retained without recoding in all three designs because of their overlapping promoter and coding sequences.

Each design was divided into 23 synthetic fragments, with 200-bp overlaps positioned within recoded coding regions. Fragment boundaries and synthetic adapters at the outer ends of the first and last fragments were identical across the three designs. Fragments were synthesized by Twist Bioscience with adapters for PCR amplification.

### Assembly, barcoding, and screening of alternative segments

For each design, 50 ng of each synthetic fragment, 50 ng of *NatMX* PCR product, 50 ng of barcoded CEN/ARS DNA, and 150 ng of BAC-vector DNA were mixed and cotransformed into BY4742.

Cells were recovered overnight and plated on YPD containing nourseothricin. Transformants were picked and grown individually in 96-well plates in the same selective medium, and cultures were pooled for plasmid extraction using the ZymoPURE Plasmid Miniprep Kit. Recovered DNA was introduced into *Escherichia coli* EPI300, and transformed cells were plated on LB agar containing chloramphenicol.

Ninety-six bacterial colonies were picked per plate and grown for frozen stocks and DNA extraction. Samples were pooled by row and column and multiplexed using the Oxford Nanopore native barcoding workflow for MinION sequencing.

Read grouping, assembly classification, and statistical analyses used Python. Each assembly carried a random 10-bp internal barcode adjacent to a fixed 18-bp sequence. Reads were basecalled using Oxford Nanopore’s Dorado basecaller at super-high accuracy (SUP) and demultiplexed by their Oxford Nanopore library barcodes. The fixed 18-bp sequence was aligned to each read to locate the adjacent assembly-specific barcode. Within each demultiplexed library, reads were grouped by their internal barcodes using a Levenshtein-distance threshold of ≤2. Read-length outliers were removed, and only clusters containing more than five reads were retained.

Reads in each group were mapped to the reference design using minimap2 ^47^, and alignments were indexed using SAMtools ^51^. A consensus sequence was generated for each of the 23 fragments by selecting the majority base at each position. A fragment was classified as present when at least 70% of its positions had a consensus base, and as recoded when it was present and its consensus sequence was closer to the recoded reference than to the native reference. Candidates with no fragments meeting the presence criterion were excluded (2 Paradoxus, 39 Eubayanus, 6 Wobble), leaving 98, 40, and 97 candidates for analysis, respectively (Figure 1D). Junctions were scored from the classifications of their flanking fragments: successful when both were recoded and unsuccessful when one or both were native (Figure 1E).

### Native-segment deletion assays for alternative designs

The ability of recoded segments to replace their native counterpart was evaluated by targeting the native *GDH3–PTA1* segment for deletion. Complete Eubayanus and Wobble assemblies were reintroduced into Cas9-expressing BY4742 for these tests. Cells were electroporated with 300 ng of a *LEU2* repair cassette flanked by 200-bp homology arms matching sequences upstream of *GDH3* and downstream of *PTA1*. Each transformation also contained approximately 1 µg of each gRNA mixture targeting *GDH3* and *PTA1*, as used in the Max deletion experiments. Transformants were selected on SC medium lacking leucine and containing nourseothricin. Eight colonies from each of two Wobble strains and one Eubayanus strain were screened by colony PCR to assess loss of the native junction and integration of the *LEU2* cassette.

### Computational design of two recoded versions of Chromosome I

Whole-chromosome Eubayanus and Wobble designs were generated using the recoding rules described above using custom Python scripts. Graphical analysis of the designs was performed in R. The retained chromosome interval extended from 300 bp upstream of *GDH3* to 841 bp downstream of *SWH1*. Wobble recoding was applied to 71 annotated coding sequences, and Eubayanus recoding to 66. In the Eubayanus design, *DEP1*, *YAT1*, *SNC1*, *YAL037C-A*, and *YAR035C-A* were retained without recoding because their counterparts were not annotated in the *S. eubayanus* FM1318 reference genome. In these cases, the non-recoded genes were located in the centers of fragments that had recoded termini.

The designs excluded native telomeric and subtelomeric sequences, retrotransposon-associated elements, *PAU7*, and the *DFP1–MST28* interval containing DUP240-family genes. We also excluded the nonessential tRNA genes *SUP56* and *YNCA0006C*. We designed both chromosomes to be intron-free. Removal of the *EFB1* intron also deleted *SNR18*. Recoding also altered the sequence of *HRA1*, which overlaps the protein-coding gene *DRS2* on the opposite strand.

*HIS3* replaced the excluded DUP240/*PAU7* region, and *LEU2* was inserted between *CYC3* and *CDC19*. In both chromosome designs, *KanMX* was placed next to the centromere in the region between *TFC3* and *NUP60*.

### DNA fragment synthesis and vector preparation for whole-chromosome assembly

Each whole-chromosome design was divided into 55 fragments of approximately 3.1 kb or less. Fragment boundaries were selected to maximize fragment length while providing at least 200 bp of overlap within a recoded gene or selectable marker. Corresponding boundaries were identical between the Eubayanus and Wobble designs. Forty-nine fragments were synthesized by Twist Bioscience and six by GenScript, including four that Twist could not synthesize because of sequence complexity. A couple GenScript products were supplied as plasmids.

The assembly vector was provided as two DNA components containing different, partially overlapping portions of *LYS2*. Their shared *LYS2* sequence enabled homologous recombination to reconstitute the complete gene. We have found that split-vector designs reduce background from vector recircularization, which was high with the single linearized pASC1 vector used for Max. The first component also contained the BAC backbone and homology to the right end of the chromosome design. The second contained *CAN1* and homology to the left end of the chromosome design. Both components carried telomere-seed sequences, CRISPR target sites, and I-SceI recognition sites. Digestion with SphI generated the assembly components and removed the BAC backbone from the second construct. The second component was then gel-purified using the Zymoclean Gel DNA Recovery Kit (Zymo Research). Assembly produced circular molecules in which the recoded chromosome sequence was flanked by telomere-seed sequences and I-SceI recognition sites for potential in vivo linearization. We did not attempt linearization in this study.

### Whole-chromosome assembly

The Eubayanus and Wobble chromosomes were assembled independently in BY4742 using lithium acetate transformation. Cells were grown to an OD₆₀₀ of approximately 0.5 in 50 mL of medium, washed twice with water, and resuspended in 1 mL of water. Aliquots of 100 µL were used for individual transformations.

Each transformation contained 50 ng of each of the 55 chromosome fragments and 200 ng of each vector component. After rehydration in sterile water, fragments were generally used as supplied by the manufacturers, but selected fragments were PCR-amplified because of low concentration or because they had been supplied in plasmids. Fragments were amplified using primers targeting the existing Twist adapter sequences and PrimeSTAR Max (Takara), then purified and concentrated using the DNA Clean & Concentrator Kit (Zymo Research). The fragments and vector components were mixed and introduced into cells following the LiAc protocol described above.

Recovered cells were plated on SC medium lacking histidine, leucine, and lysine and containing G418. Cells from each transformation were divided between dextrose- and galactose-containing plates. Galactose induced native-chromosome destabilization to facilitate subsequent recovery of euploid replacement strains. Parallel plating on dextrose allowed colony recovery without inducing destabilization, even if the recoded chromosome could not replace native Chromosome I. Colonies were transferred to 96-well plates for growth, frozen-stock preparation, and DNA extraction.

All colonies recovered on galactose-containing medium were subsequently streaked onto medium containing 5-fluoroorotic acid (5-FOA) to select for loss of native Chromosome I. Eubayanus survivors were retained for sequencing and archiving; no Wobble colonies survived this initial counterselection.

### Sequencing and analysis of whole-chromosome assemblies

Individual colonies were grown for two days in 750 µL of the appropriate selective medium at 30°C in 96-well plates. Cells were washed, and genomic DNA was extracted using the DNeasy 96 Blood & Tissue Kit with the Qiagen yeast DNA-extraction procedure. DNA was quantified using the Qubit dsDNA High Sensitivity assay.

Libraries were prepared using 100 ng DNA when available; for samples below 10 ng/µL, up to 10 µL DNA was used. DNA was tagmented with Illumina Nextera enzyme in custom buffer (20 mM Tris, pH 7.5, 10 mM MgCl₂, 20% dimethylformamide) at 55°C for four minutes. Reactions were diluted with 100 µL water and purified using the Qiagen MinElute kit. DNA was eluted in 20 µL water preheated to 55°C.

PCR reactions contained 10 µL of purified tagmented DNA, 10 µL of 5× Phusion buffer, 6 µL of 2.5 mM dNTP mix, 1 µL each of 10 µM P1 and P2 primers, 1 µL each of 1 µM row- and column-specific index adapters, 20.7 µL of water, and 0.3 µL of Phusion polymerase. Products were checked by gel electrophoresis, pooled, and size-selected by gel extraction for fragments of 350–800 bp.

Libraries were submitted to Novogene for 150-bp paired-end sequencing on an Illumina NovaSeq X Plus for a partial lane with expectations of at least 100 Gb of data with >85% having a quality score above 30. We performed analyses using custom Python scripts. Reads were aligned using BWA-MEM to a combined reference composed of the S288C genome with the corresponding recoded chromosome design added to it ^52^. Alignments were filtered using SAMtools (-F 2308) to retain primary mapped alignments. Variants were called using BCFtools in haploid mode from reads with mapping quality >20. Variant calls were retained only if their quality score was >50 and read depth was >5. Single-nucleotide calls were removed if the alternate allele matched the native base at the corresponding position.

Native Chromosome I loss was assessed based on the depth of sequencing observed for native and recoded Chromosome I coding regions. Loss was called when the native-to-recoded coding-depth ratio was <0.2, corresponding to recoded depth greater than five times native depth.

Long-read sequencing was additionally used to confirm the structure of the recoded chromosome in EubE2 and assess relative chromosome copy number. A cell pellet was submitted to Plasmidsaurus for whole-genome Oxford Nanopore sequencing with super-high-accuracy basecalling. To confirm structure, reads were assembled de novo with Flye (--nano-hq) and polished with Oxford Nanopore’s Medaka ^53^. The assembly was aligned to the recoded Chromosome I design with minimap2 and checked for deletions relative to the design.

### Plasmid-based supplementation of *TFC3* in Wobble strains

To test whether the *TFC3* design error prevented native-chromosome replacement, we constructed a plasmid carrying Eubayanus-recoded *TFC3*. *TFC3* was amplified from EubD7, a previously sequenced euploid strain, with terminal overlaps to the *HygMX* and CEN fragments. These two fragments were also PCR-amplified with matching overlaps. All three fragments were cotransformed into the analyzed Wobble clones by lithium acetate transformation, using 200 ng per fragment. The next day, cells were plated on YPD containing G418 and hygromycin. Two colonies from each transformation were screened by PCR across the junction between *TFC3* and *HygMX*.

Both colonies from Wob Clone 1 were PCR-positive and were used for native-chromosome elimination tests. Cells were resuspended in water, and 1 µL of the suspension was plated on galactose-containing SC medium lacking leucine, lysine, and histidine and supplemented with G418 and hygromycin. After four days of growth to induce native-centromere destabilization, cells were replica-plated onto SC medium lacking leucine, lysine, and histidine and containing 5-FOA to select for native-chromosome loss.

Three colonies grew after five days of counterselection. Each colony was resuspended in water, and DNA was extracted using the Quick-DNA Fungal/Bacterial Miniprep Kit (Zymo Research). PCR assays targeting the left and right ends of native Chromosome I were used to assess retention of native chromosome sequences.

### Growth assays

Recoded strains and BY4742 controls carrying equivalent selectable markers were streaked from frozen stocks onto SC medium containing dextrose and G418 and lacking lysine, leucine, and histidine. Single colonies were inoculated into 750 µL of selective liquid medium in 96-well deep-well plates, with strain positions randomized. Cultures were incubated at 30°C with shaking at 200 rpm for three days. A 250-µL aliquot of each culture was then transferred into 500 µL of fresh medium and grown for an additional day before growth measurements. The same source plate was used to seed both liquid and solid growth assays. The EubE2 experiment included 30 BY4742 and 15 EubE2 biological replicates, whereas the Wobble experiment included 20 BY4742 replicates and 10 each of Wob Clone 1 and Wob Clone 2. Outer wells were inoculated with BY4742 but excluded from analysis to limit the influence of edge effects.

For liquid growth measurements, 2 µL of each resuspended source culture was transferred into 150 µL of fresh selective medium in Costar 96-well flat-bottom plates. Plates were sealed with Breathe-Easy membranes and incubated in a BioTek Epoch 2 microplate spectrophotometer controlled by Agilent BioTek Gen6 Data Analysis Software at 30°C with continuous double-orbital shaking. OD₆₀₀ was measured every 10 minutes for 72 hours or until all strains reached stationary phase. One liquid-assay run was performed per experiment.

Growth curves and colony images were analyzed using custom Python scripts. Plots were prepared using Python and R. OD₆₀₀ measurements were corrected for the blank and each well’s baseline, defined as the mean of its first three readings. Linear regressions of ln(corrected OD₆₀₀) against time were fitted over sliding windows of consecutive readings. Windows were excluded if any corrected value fell below the minimum OD₆₀₀ threshold or the fit had R² < 0.95. The steepest retained slope defined the maximum specific growth rate (μ◻ₐₓ), from which doubling time was calculated as ln(2)/μ◻ₐₓ and converted to minutes.

For solid-medium assays, 200 µL of each resuspended source culture was transferred into a flat-bottom plate and pinned onto four selective agar plates using a Singer ROTOR instrument. Plates were incubated at 30°C in unsealed plastic bags containing damp paper towels to limit desiccation. Plates were photographed at multiple time points using a Singer PIXL instrument.

Colony areas were quantified using a custom Python pipeline. Images were converted to 8-bit grayscale and background-corrected using white top-hat filtering. Pixels exceeding the local background by more than 10 gray levels were grouped into connected components and assigned to the colony grid by their centroids. Components were excluded if they fell outside the grid, had areas below 15 or above 8,000 pixels², or had a major-to-minor axis ratio >2.5. The largest valid component near each grid-cell center was retained, with ties resolved by proximity to the center. Segmentation masks were visually inspected to verify colony detection and exclude bubbles, reflections, and debris. Colony area was recorded in pixels². For both assays, measurements were linked to strains using plate-layout files before downstream analysis.

Growth measurements of strains carrying synthetic chromosomes were compared with those of BY4742 controls using two-sided Welch’s *t*-tests. Both Wobble strains were compared with the same BY4742 controls; *P* values were adjusted using the Holm method across the two strain-versus-control comparisons, separately for doubling time and colony area ^54^. EubE2 comparisons were not adjusted because each assay involved only one comparison with BY4742.

### RNA sequencing and allele-specific expression

For the Wobble aneuploid, Eubayanus EubE2, and BY4742 control samples, individual colonies were inoculated into 2× YPD containing G418 and grown for several hours to OD₆₀₀ < 1. Cells were pelleted, washed with 5 mL of 1× phosphate-buffered saline (PBS), and resuspended in 1 mL of 1× PBS. Cells were divided among five tubes before freezing, allowing separate aliquots to be shipped for further analyses without thawing. For the aneuploid samples, the cells were frozen using dry ice. The euploid strains were frozen with liquid nitrogen. Plasmidsaurus prepared stranded, single-end 3′ libraries incorporating unique molecular identifiers (UMIs). Two independently grown cultures of each clone, Wobble clone 1 and Wobble clone 2, were sequenced, yielding 9.26–19.95 million reads per library. Three EubE2 cultures and six BY control cultures were submitted for sequencing.

For Wobble-bearing aneuploid strains, sequence differences between native and recoded alleles were used to distinguish their transcripts. Each clone was analyzed against a clone-specific reference containing the SGD R64-5-1 genome and its recoded Chromosome I sequence. Capture windows extended up to 400 nucleotides beyond annotated transcript 3′ ends. References, callable positions, and allele counts were generated used Python. Expression analyses and plotting used R.

Reads were processed with fastp using a Q15 quality threshold, a minimum length of 50 nucleotides, and poly-X trimming, then aligned using STAR (unique alignments and deduplicated using UMICollapse ^55^. Molecule counts were restricted to primary, uniquely mapped, correctly stranded, ungapped alignments with mapping quality ≥20.

To limit ambiguity from paralogs or regions with little or no recoding, we assessed whether 50–94-nucleotide sequence windows could distinguish native and recoded Chromosome I alleles. A position was considered callable if the corresponding window differed between the native and recoded alleles and did not exactly match another genomic location. Genes were included only if at least 50% of their positions were callable and they had at least 20 informative UMIs per culture. *SSA1* was excluded because it did not meet the callability threshold.

To normalize counts across samples with variable library sizes, the total number of informative UMIs in each culture was used as an offset. Each clone was analyzed separately using robust edgeR quasi-likelihood tests with the model ∼ culture + allele ^56,57^. Multiple testing was controlled using the Benjamini–Hochberg procedure.

For the Eubayanus vs. BY4742 comparison, three EubE2 cultures and six BY4742 control cultures. One EubE2 library was excluded from analysis due to a comparatively low number of mapped reads. For between strains comparisons, reads were processed with fastp, aligned using STAR to a combined reference containing the SGD R64-5-1 genome and Eubayanus-recoded Chromosome I, and deduplicated using UMICollapse ^58,59^. Counts were generated using featureCounts (-s 1 -M --fraction) with strand-aware windows spanning each annotated gene and up to 400 nucleotides beyond its 3′ end ^60^. Differential expression was analyzed in edgeR using a group-only model for BY4742 and EubE2, without additional covariates. The primary analysis included 8 libraries. Genes were filtered using filterByExpr, counts were normalized using the trimmed mean of M-values (TMM) method ^61^, and differential expression was tested using robust quasi-likelihood models and glmQLFTest ^56^. Benjamini–Hochberg correction was applied across all 5,245 tested genes ^62^. Genes with an FDR ≤0.05 were considered differentially expressed.

### Quantitative proteomics and RNA–protein comparisons

We used quantitative mass spectrometry to compare RNA and protein abundance in EubE2 and two Wobble clones. Independently grown cultures of each strain—three EubE2, two Wobble clone 1, two Wobble clone 2, and sixBY4742 controls—were grown in selective medium. Cells from the same cultures used for RNA sequencing were also used for proteomics. Proteomics samples were submitted to the USC Alfred E. Mann Multi-Omics Mass Spectrometry Core.

Cells were lysed in 1% sodium dodecyl sulfate, 50 mM triethylammonium bicarbonate (TEAB), and Halt Protease and Phosphatase Inhibitor Cocktail (Thermo Fisher Scientific). Protein concentration was determined using a BCA Protein Assay. Proteins (20 µg per sample) were reduced and alkylated with 10 mM tris(2-carboxyethyl)phosphine and 40 mM chloroacetamide for 20 minutes at 95°C. For buffer exchange, 250 µg of a 1:1 mixture of SP3 SpeedBead Magnetic Carboxylate-Modified Particles was added (Cytiva) ^63^. Ethanol was added to a final concentration of 55%, and samples were gently agitated for 15 minutes to facilitate protein binding, followed by three washes with 80% ethanol. Proteins were eluted from the beads with 50 µL of 50 mM TEAB containing 1 µg of mass spectrometry-grade Trypsin/Lys-C Mix (Promega) and digested for 16 hours at 37°C.

Peptides (500 ng per injection) were separated on a PepMap Neo UHPLC C18 column (2-µm particles, 150 µm × 150 mm; Thermo Fisher Scientific, DNV150150PN) using a Vanquish Neo UPLC system. Solvent A was 0.1% formic acid, and solvent B was acetonitrile/water/formic acid (80/20/0.1, v/v/v). The 60-minute gradient used the following time/%B/flow-rate settings (minutes/%/µL min⁻¹): 0/5/2.45, 0.5/6/1.75, 37.5/20/1.75, 56.5/35/1.75, 58/55/2.45, 58.5/99/2.45, and 60/99/2.45.

Eluted peptides were introduced into a nanospray ionization source coupled to an Orbitrap Astral mass spectrometer (Thermo Fisher Scientific) operated in data-independent acquisition mode. Full MS scans were acquired in the Orbitrap (m/z 380–980; automatic gain control [AGC] target 500%; maximum injection time 3 ms; resolution 240,000 at m/z 200). MS² scans were acquired in the Astral analyzer using 4 m/z isolation windows, 25% HCD collision energy, AGC target 300%, and a maximum injection time of 3 ms.

Spectra were searched using CHIMERYS in Proteome Discoverer 3.3 (Thermo Fisher Scientific) against sequence databases that included the *Saccharomyces cerevisiae* proteome and common mass-spectrometry contaminants ^64^. Static modifications included carbamidomethylation of cysteine (+57.021 Da), and the dynamic modification was methionine oxidation (+15.995 Da). Peptide identification and quantification used b⁺ and y⁺ fragment ions from tryptic peptides. Exported normalized abundance values were processed using Python. Protein differential-abundance analyses and plotting used R; regression used base R; one-way analysis of variance used Python.

For each Wobble clone, we tested whether Chromosome I proteins were less abundant than predicted from RNA abundance. Protein abundances were averaged on the log₂ scale across each clone’s two replicates, and RNA values were expressed as log₂ counts per million (CPM). Ordinary least-squares regression models predicted log₂ protein abundance from log₂ RNA abundance using genes on Chromosomes II–XVI. These genes were restricted to an RNA abundance window based on the range observed for Chromosome I genes, with a ±10% margin. This filtering retained 3,764 genes for Wobble clone 1 and 3,788 for Wobble clone 2. For each gene, we calculated a residual as the observed minus predicted log₂ protein abundance. Negative residuals indicated lower protein abundance than predicted. Residuals for the 63 Chromosome I genes in each clone were compared with those for genes on chromosomes II–XVI using one-way ANOVA (F(1, 3825) = 9.46, P = 2.1 × 10⁻³ and F(1, 3849) = 7.49, P = 6.2 × 10⁻³, respectively). For the EubE2-versus-control comparison, abundances of zero or less were treated as missing. Per-file normalized abundances were log₂-transformed, median-centered, and cyclic-loess normalized. The cyclic-loess step addressed an intensity-dependent trend remaining after median centering, in which low-abundance proteins appeared decreased. Only proteins with positive input abundance values in all samples were retained (4,694 of 4,857), and no missing values were imputed. For each protein, we tested whether mean normalized log₂ abundance differed between EubE2 and controls using limma’s empirical-Bayes moderated *t*-test ^65^. Benjamini–Hochberg (BH) correction was applied across all 4,694 proteins, with differential abundance defined at BH-adjusted *P* ≤ 0.05.

For EubE2 RNA–protein comparisons, protein symbols were mapped to open reading frame (ORF) identifiers using aliases in the SGD R64-5-1 GFF annotation. When more than one UniProt accession mapped to one ORF, the accession with the most peptides was retained. RNA log₂ fold changes were obtained from the edgeR robust quasi-likelihood analysis comparing EubE2 with BY4742. Protein log₂ fold changes were calculated as the difference between mean normalized log₂ abundances in EubE2 and controls. Matching the datasets by ORF yielded 4,135 genes, including 58 on Chromosome I. Genes quantified by only one assay were retained only in the corresponding RNA or protein panels. Spearman’s rank correlation coefficient (ρ) was calculated between paired RNA and protein log₂ fold changes across all matched genes and separately for the 57 Chromosome I genes.

### Gene Ontology enrichment and statistical analysis

We ran statistical tests in Python and R. Gene Ontology (GO) enrichment was restricted to the yeast biological-process GO slim rather than the full set of GO terms ^66,67^. We used the go-basic.obo (release 2026-06-15) and the SGD GAF 2.2 annotations generated (downloaded 2026-05-21). Only biological-process annotations were retained, and entries carrying the NOT qualifier were excluded. Annotations were propagated through is_a and part_of relationships without filtering by evidence code.

Enrichment was evaluated using one-sided hypergeometric tests for GO-slim terms represented by at least five background genes. Background genes were assay-specific: 4,373 annotated genes for RNA and 3,930 for protein. The selectable markers *CAN1*, *HIS3*, *LEU2*, and *LYS2* were excluded from all GO tests. Increased and decreased RNA and protein abundance lists were tested separately, with Benjamini-Hochberg correction for multiple testing applied independently to each of the four assay-by-direction analyses. Overlapping terms were not merged.

### Use of Large Language Models

Large language models from OpenAI (GPT-5 and GPT-6 model series) and Anthropic (Claude 5 model series) were used by authors to aid in the process of data analysis and manuscript editing. The authors take full responsibility for all content.

## Data, code, and materials availability

Raw data will be submitted to appropriate repositories during review. Intermediate data and all code needed to reproduce analyses in the paper are provided as Auxiliary supplementary materials in the Figshare repository associated with this submission.

## Acknowledgments

We thank Whitaker Cohn for help with protein mass spectrometry, Zachary Krieger for sharing the BY4742 strain with *CAN1* replaced by Cas9, and Shawn H. Yang for early discussions about chromosome designs. We also thank members of the Ehrenreich laboratory for helpful discussions and comments on the manuscript.

## References

1. Coradini, A. L. V., Hull, C. B. & Ehrenreich, I. M. Building genomes to understand biology. Nat. Commun. 11, 6177 (2020).

2. James, J. S., Dai, J., Chew, W. L. & Cai, Y. The design and engineering of synthetic genomes. Nat. Rev. Genet. 26, 298–319 (2025).

3. Koster, C. C. et al. De novo design of synthetic microbial genomes. Nat. Rev. Bioeng. 4, 523–540 (2026).

4. Lusk, D. T. & Ehrenreich, I. M. Synthetic Chromosomes in Yeast: A Platform for Understanding and Programming Eukaryotic Life. Microb. Biotechnol. 19, e70444 (2026).

5. Annaluru, N. et al. Total Synthesis of a Functional Designer Eukaryotic Chromosome. Science 344, 55–58 (2014).

6. Hutchison, C. A. et al. Design and synthesis of a minimal bacterial genome. Science 351, aad6253 (2016).

7. Fredens, J. et al. Total synthesis of Escherichia coli with a recoded genome. Nature 569, 514–518 (2019).

8. Coradini, A. L. V. et al. Building synthetic chromosomes from natural DNA. Nat. Commun. 14, 8337 (2023).

9. Robertson, W. E. et al. Escherichia coli with a 57-codon genetic code. Science 390, eady4368 (2025).

10. Gibson, D. G. et al. Complete Chemical Synthesis, Assembly, and Cloning of a Mycoplasma genitalium Genome. Science 319, 1215–1220 (2008).

11. Gibson, D. G. et al. One-step assembly in yeast of 25 overlapping DNA fragments to form a complete synthetic Mycoplasma genitalium genome. Proc. Natl. Acad. Sci. 105, 20404–20409 (2008).

12. Postma, E. D. et al. A supernumerary designer chromosome for modular in vivo pathway assembly in Saccharomyces cerevisiae. Nucleic Acids Res. 49, 1769–1783 (2021).

13. Gibson, D. G. et al. Creation of a Bacterial Cell Controlled by a Chemically Synthesized Genome. Science 329, 52–56 (2010).

14. Venetz, J. E. et al. Chemical synthesis rewriting of a bacterial genome to achieve design flexibility and biological functionality. Proc. Natl. Acad. Sci. 116, 8070–8079 (2019).

15. Mitchell, L. A. et al. De novo assembly and delivery to mouse cells of a 101 kb functional human gene. Genetics 218, iyab038 (2021).

16. Liu, Y. et al. De novo assembly and delivery of synthetic megabase-scale human DNA into mouse early embryos. Nat. Methods 22, 1686–1697 (2025).

17. Pinglay, S. et al. Synthetic regulatory reconstitution reveals principles of mammalian Hox cluster regulation. Science 377, eabk2820 (2022).

18. Richardson, S. M. et al. Design of a synthetic yeast genome. Science 355, 1040–1044 (2017).

19. Mitchell, L. A. et al. Synthesis, debugging, and effects of synthetic chromosome consolidation: synVI and beyond. Science 355, eaaf4831 (2017).

20. Zhao, Y. et al. Debugging and consolidating multiple synthetic chromosomes reveals combinatorial genetic interactions. Cell 186, 5220–5236.e16 (2023).

21. Goold, H. D. et al. Construction and iterative redesign of synXVI a 903 kb synthetic Saccharomyces cerevisiae chromosome. Nat. Commun. 16, 841 (2025).

22. Datta, A., Hendrix, M., Lipsitch, M. & Jinks-Robertson, S. Dual roles for DNA sequence identity and the mismatch repair system in the regulation of mitotic crossing-over in yeast. Proc. Natl. Acad. Sci. 94, 9757–9762 (1997).

23. Presnyak, V. et al. Codon Optimality Is a Major Determinant of mRNA Stability. Cell 160, 1111–1124 (2015).

24. Gamble, C. E., Brule, C. E., Dean, K. M., Fields, S. & Grayhack, E. J. Adjacent Codons Act in Concert to Modulate Translation Efficiency in Yeast. Cell 166, 679–690 (2016).

25. Walsh, I. M., Bowman, M. A., Soto Santarriaga, I. F., Rodriguez, A. & Clark, P. L. Synonymous codon substitutions perturb cotranslational protein folding in vivo and impair cell fitness. Proc. Natl. Acad. Sci. 117, 3528–3534 (2020).

26. Shen, X., Song, S., Li, C. & Zhang, J. Synonymous mutations in representative yeast genes are mostly strongly non-neutral. Nature 606, 725–731 (2022).

27. Kruglyak, L. et al. Insufficient evidence for non-neutrality of synonymous mutations. Nature 616, E8–E9 (2023).

28. Shen, X., Song, S., Li, C. & Zhang, J. Further Evidence for Strong Nonneutrality of Yeast Synonymous Mutations. Mol. Biol. Evol. 41, msae224 (2024).

29. Wang, K. et al. Defining synonymous codon compression schemes by genome recoding. Nature 539, 59–64 (2016).

30. Nyerges, A. et al. Probing the limits of genetic recoding using multi-omics-guided evolution. Nat. Commun. 17, 5311 (2026).

31. Yang, S. H. et al. Synthetic collinearization of a chromosome segment enables genetic dissection of incompatibility between distant genera. Genetics iyag306 (2026) doi:10.1093/genetics/iyag306.

32. O’Connor, J. P. & Peebles, C. L. PTA1, an Essential Gene of Saccharomyces cerevisiae Affecting Pre-tRNA Processing. Mol. Cell. Biol. 12, 3843–3856 (1992).

33. Peris, D. et al. Macroevolutionary diversity of traits and genomes in the model yeast genus Saccharomyces. Nat. Commun. 14, 690 (2023).

34. Liti, G., Barton, D. B. H. & Louis, E. J. Sequence Diversity, Reproductive Isolation and Species Concepts in Saccharomyces. Genetics 174, 839–850 (2006).

35. Hebly, M. et al. S. cerevisiae × S. eubayanus interspecific hybrid, the best of both worlds and beyond. FEMS Yeast Res. 15, fov005 (2015).

36. Percudani, R., Pavesi, A. & Ottonello, S. Transfer RNA gene redundancy and translational selection in *Saccharomyces cerevisiae*1. J. Mol. Biol. 268, 322–330 (1997).

37. Uzarska, M. A. et al. Mitochondrial Bol1 and Bol3 function as assembly factors for specific iron-sulfur proteins. eLife 5, e16673 (2016).

38. Luo, Z. & van Vuuren, H. J. J. Functional analyses of PAU genes in Saccharomyces cerevisiae. Microbiology 155, 4036–4049 (2009).

39. Engel, S. R. et al. Saccharomyces Genome Database: advances in genome annotation, expanded biochemical pathways, and other key enhancements. Genetics 229, iyae185 (2025).

40. Samanta, M. P., Tongprasit, W., Sethi, H., Chin, C.-S. & Stolc, V. Global identification of noncoding RNAs in Saccharomyces cerevisiae by modulating an essential RNA processing pathway. Proc. Natl. Acad. Sci. 103, 4192–4197 (2006).

41. Hill, A. & Bloom, K. Genetic Manipulation of Centromere function. Mol. Cell. Biol. 7, 2397–2405 (1987).

42. McManus, C. J., May, G. E., Spealman, P. & Shteyman, A. Ribosome profiling reveals post-transcriptional buffering of divergent gene expression in yeast. Genome Res. 24, 422–430 (2014).

43. Gietz, R. D. & Schiestl, R. H. High-efficiency yeast transformation using the LiAc/SS carrier DNA/PEG method. Nat. Protoc. 2, 31–34 (2007).

44. Kannan, K. et al. One step engineering of the small-subunit ribosomal RNA using CRISPR/Cas9. Sci. Rep. 6, 30714 (2016).

45. Baker Brachmann, C., et al. Designer deletion strains derived from Saccharomyces cerevisiae S288C: A useful set of strains and plasmids for PCR-mediated gene disruption and other applications. Yeast 14, 115–132 (1998).

46. Nakamura, Y., Gojobori, T. & Ikemura, T. Codon usage tabulated from international DNA sequence databases: status for the year 2000. Nucleic Acids Res. 28, 292 (2000).

47. Li, H. Minimap2: pairwise alignment for nucleotide sequences. Bioinformatics 34, 3094–3100 (2018).

48. Yue, J.-X. et al. Contrasting evolutionary genome dynamics between domesticated and wild yeasts. Nat. Genet. 49, 913–924 (2017).

49. Baker, E. et al. The Genome Sequence of Saccharomyces eubayanus and the Domestication of Lager-Brewing Yeasts. Mol. Biol. Evol. 32, 2818–2831 (2015).

50. Needleman, S. B. & Wunsch, C. D. A general method applicable to the search for similarities in the amino acid sequence of two proteins. J. Mol. Biol. 48, 443–453 (1970).

51. Danecek, P. et al. Twelve years of SAMtools and BCFtools. GigaScience 10, giab008 (2021).

52. 52. Li, H. Aligning sequence reads, clone sequences and assembly contigs with BWA-MEM. Preprint at 10.48550/arXiv.1303.3997 (2013).

53. Kolmogorov, M., Yuan, J., Lin, Y. & Pevzner, P. A. Assembly of long, error-prone reads using repeat graphs. Nat. Biotechnol. 37, 540–546 (2019).

54. Holm, S. A Simple Sequentially Rejective Multiple Test Procedure. Scand. J. Stat. 6, 65–70 (1979).

55. Chen, S., Zhou, Y., Chen, Y. & Gu, J. fastp: an ultra-fast all-in-one FASTQ preprocessor. Bioinformatics 34, i884–i890 (2018).

56. Robinson, M. D., McCarthy, D. J. & Smyth, G. K. edgeR: a Bioconductor package for differential expression analysis of digital gene expression data. Bioinformatics 26, 139–140 (2010).

57. Lun, A. T. L., Chen, Y. & Smyth, G. K. It’s DE-licious: A Recipe for Differential Expression Analyses of RNA-seq Experiments Using Quasi-Likelihood Methods in edgeR. in Statistical Genomics: Methods and Protocols (eds Mathé, E. & Davis, S.) 391–416 (Springer, New York, NY, 2016). doi:10.1007/978-1-4939-3578-9_19.

58. Dobin, A. et al. STAR: ultrafast universal RNA-seq aligner. Bioinformatics 29, 15–21 (2013).

59. Liu, D. Algorithms for efficiently collapsing reads with Unique Molecular Identifiers. PeerJ 7, e8275 (2019).

60. Liao, Y., Smyth, G. K. & Shi, W. featureCounts: an efficient general purpose program for assigning sequence reads to genomic features. Bioinformatics 30, 923–930 (2014).

61. Robinson, M. D. & Oshlack, A. A scaling normalization method for differential expression analysis of RNA-seq data. Genome Biol. 11, R25 (2010).

62. Benjamini, Y. & Hochberg, Y. Controlling the False Discovery Rate: A Practical and Powerful Approach to Multiple Testing. J. R. Stat. Soc. Ser. B Methodol. 57, 289–300 (1995).

63. Hughes, C. S. et al. Single-pot, solid-phase-enhanced sample preparation for proteomics experiments. Nat. Protoc. 14, 68–85 (2019).

64. Frejno, M. et al. Unifying the analysis of bottom-up proteomics data with CHIMERYS. Nat. Methods 22, 1017–1027 (2025).

65. Ritchie, M. E. et al. limma powers differential expression analyses for RNA-sequencing and microarray studies. Nucleic Acids Res. 43, e47 (2015).

66. Ashburner, M. et al. Gene Ontology: tool for the unification of biology. Nat. Genet. 25, 25–29 (2000).

67. 67. The Gene Ontology Consortium. The Gene Ontology knowledgebase in 2026. Nucleic Acids Res. 54, D1779–D1792 (2026).

